# The formal demography of kinship VIII: Heterogeneity and kinship inequality

**DOI:** 10.64898/2026.12.01.770529

**Authors:** Hal Caswell

## Abstract

**Background:** Inequality among individuals in their kinship networks has drawn increasing attention from demographers and population biologists. The matrix kinship model computes kinship networks from demographic rates. These imply inequalities when compared across conditions (times, countries, social factors). However, studies have been limited to inequalities in expected kin structures. The role of stochastic differences has been neglected.

**Objectives:** Develop methods to calculate within-group and between-group components of kinship inequality. By doing so, putting kinship inequality on the same footing as studies of inequality in longevity, healthy longevity, and lifetime reproduction.

**Methods:** Calculating kinship inequality combines three recent developments in stochastic demography: (1) the stochastic matrix kinship model, (2) new methods to partition inequality in multi-factor study designs into main effects and interactions, and (3) the Markov chain with rewards (MCWR) method to compute statistics of lifetime kin overlap.

**Results:** The general method is presented, and applied to two examples. The first calculates inequality across a demographic transition in Japan between 1947 and 2024. The second is a two-factor analysis of inequality due to time and race in the United States. Methods are shown for (possibly weighted) kin numbers, dependency, and sampling uncertainty.

**Contribution:** The study of social and economic factors and their contributions to inequality in lifespan has been fruitful. Kinship has been neglected. The tools in this paper make it possible to compute inequalities in any function of the kinship network and to partition those inequalities into their sources, including stochastic within-group processes and multi-factor between-group heterogeneity.

## 1 Introduction

Something is missing in studies of kinship inequality. The term describes differences between the kinship experience of individuals, differences that may manifest across different ages, different times, different countries, different environmental conditions, or as influenced by diverse social factors. Kinship models, particularly the matrix kinship model (from Caswell 2019 through Caswell and de Vries 2025) and its software implementation in DemoKin (Williams et al., 2023) have become a powerful tool for such analyses.

The model calculates the kinship network of a focal individual (called Focal) implied by a set of demographic rates. For example, Caswell (2019, 2020); Caswell and Song (2021); Jiang et al. (2023, 2025*b*) have compared kinship networks in countries before and after major demographic transitions. Alburez-Gutierrez et al. (2023) compared kinship networks among all countries in the world over a 150-year period from 1950 to 2100 (the future networks based on projections by the United Nations). Feng et al. (2025) contrasted the present and future burden of dementia in 194 countries from 1990 to 2050, calculating a kinship dependency ratio in terms of the potential for family care. Also motivated by concerns about family care, Adhikari et al. (2026) compared the kin networks of Indian states and of rural and urban areas. As an environmental comparison, in the broad sense of that term, Acosta et al. (2026) used the kinship model to explore the burden of bereavement under the impact of a brutal armed conflict. Racial inequalities have been explored by Song and Caswell (2021) in terms of the impact of unemployment and Feng et al. (2024) in terms of the burden of dementia caregiving.

Valuable as they are, these analyses reveal only part of kinship inequality, because they neglect the within-group differences among individuals. Economists recognize the importance of this (e.g., “Inequality among all the world’s citizens reflects the combined impact of inequality within countries and the inequality between countries” (Atkinson, 2015, p. 42)). The within-group component has been missing to date in studies of kinship inequality. Comparison of mean kin numbers between years or countries or races cannot reveal the differences among individuals within those groups, and thus only captures part of kinship inequality.

In studies of longevity, healthy longevity, and lifetime reproduction, demographers have partitioned inequality into within-group and between-group components (e.g., Vaupel, 1988; Tuljapurkar and Edwards, 2011; van Raalte et al., 2012; Caswell, 2023, 2026*a*; van Daalen et al., 2022). However, this approach has not yet been applied to kinship. The reason is simple: the matrix kinship model on which such analyses could be based has only recently been extended to include stochastic variation among individuals (Caswell, 2024). This paper presents a set of methods to quantitatively account for both within- and between-group inequality in kinship networks, regardless of the nature of the groups, and for single-factor and multi-factor study designs.

Studies of inequality require an index to measure the variation among individuals. Economists have derived many (e.g., Shorrocks 1982, Sen 1997, Chap. 2), some of which have been applied to demographic outcomes (e.g., Anand and Nanthikesan, 2000; Shkolnikov et al., 2003; van Raalte et al., 2012). In this paper I use the variance as a measure of inequality because it can be additively partitioned into within-group and between-group components.

The other family of additively decomposable indices are entropy-based, including the Thiel index. The Gini coefficient, popular among economists, cannot be additively partitioned into within-group and between-group components.

The ability to partition kinship inequality relies on the combination of three recently developed methods.

1. The stochastic version (Caswell, 2024) of the matrix kinship model. This model treats individual survival and fertility (and stage transitions if applicable) as stochastic events. It calculates the mean and the covariance of the age distribution of each type of kin at each age of Focal. The covariance result is the key to calculating the within-group component of kin inequality.
2. The Markov chain with rewards (MCWR) model (van Daalen and Caswell, 2017; Caswell and de Vries, 2025). This model treats Focal’s lifetime and the kin she experiences at each age as stochastic variables, and provides the mean and variance of the lifetime individual overlap with kin.
3. New methods for partitioning variance in multifactor mixture models into within-group and between-group components (Caswell and van Daalen, 2025; Caswell, 2026*a*,*b*). It is now possible to inequality into a a set of between-group components due to each factor and to all possible interactions among factors.

In what follows I will outline these analytical methods as they apply to kinship inequality and then apply them in combination to two examples.

## 2 Analytical methods

### 2.1 Notation

Matrices are written as upper case bold characters (e.g., **U**) and vectors as lower case bold characters (e.g., **m**). Matrices and vectors with a tilde have an internal block structure that is specified when they are defined. Vectors are column vectors by default; **x**^T^ is the transpose of **x**. The vector **1** is a vector of ones, and the matrix **I** is the identity matrix. When necessary, subscripts are used to denote the size of a vector or matrix; e.g., **I**_*ω*_ is an identity matrix of size *ω* × *ω*. The diagonal operator *D*(**x**) creates a diagonal matrix with **x** on the diagonal. The symbol ◦ denotes the Hadamard, or element-by-element product (implemented by .* in Matlab and by * in R). The element-by-element quotient of **A** and **B** is **A** ⊘ **B**. The symbol ⊗ denotes the Kronecker product. The vec operator stacks the columns of a *m* × *n* matrix into a *mn* × 1 column vector. The notation ∥**x**∥ denotes the 1-norm of **x**. The functions *E*(·), *V* (·), and **C**(·) denote the mean, variance, and covariance matrix respectively.

### 2.2 The stochastic kinship model

Each type of kin of Focal is treated as a population. Individual kin may die, and new kin may recruit due to the fertility of some other type of kin (e.g., new grandchildren from the fertility of children). This model has been developed in a series of papers starting from a one-sex, age-classified, deterministic, time-invariant model that has been extended to include multistate, two-sex, time-varying, and stochastic versions, and to examine bereavement and kin overlap (Caswell, 2019, 2020; Caswell and Song, 2021; Caswell, 2022; Caswell et al., 2023; Caswell, 2024; Caswell and de Vries, 2025).

The deterministic model for an arbitrary kin type **k** is

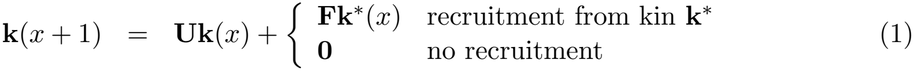

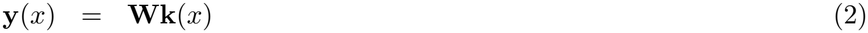

where **k**(*x*) is the kin age distribution vector at age *x* of Focal, **U** is the survival matrix, **F** is the fertility matrix, and **k**_0_ is the initial condition. The rates incorporated in **U** and **F** apply to the entire population. The vector or scalar **y**(*x*) is an output computed as a function (in this case a linear combination) of the elements of **k**. The matrix **W** defines the output function. Examples include the total number of kin, or the number of kin in any age class or subset of age classes.

In the stochastic version of this model (Caswell, 2024) the kinship vector **k** is a random variable with a mean *E*(**k**(*x*)) and covariance matrix **C**(*x*) at age *x* of Focal. The model projects the block-structured vector

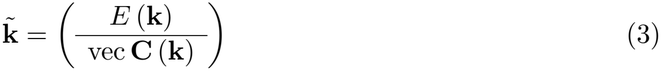

using block-structured matrices given in the expression

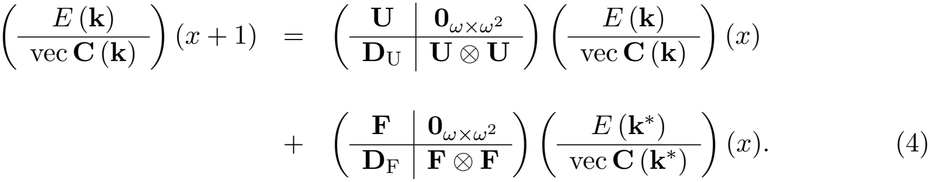

or, more compactly,

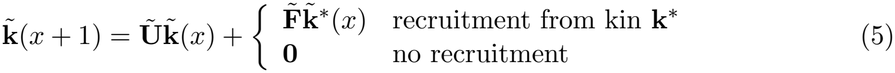

where the tilde indicates the block-structured vectors and matrices. The fertility term in (4) is replaced by vector of zeros for kin types with no recruitment. The matrices **D**_U_ and **D**_F_ are given in Caswell (2024). Comparing equations (4) and (1) shows that the deterministic model is in fact the expected value of the stochastic model.

For the moment, focus on a dependent variable given by some linear transformation **y** of the kin vector **k**. This includes total numbers of kin, numbers of kin in some specific set of kin ages, numbers of kin weighted by any age-specific factor, such as prevalence of disease (Feng et al., 2025), employment (Song and Caswell, 2022), living conditions, education, and so on. For any of these cases, the dependent variable is given by

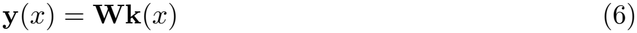

for some matrix **W**. The expected value and the covariance matrix of **y** are

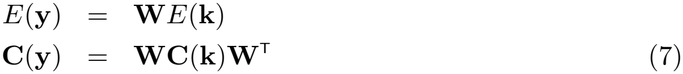

which are calculated from the output 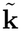 of the stochastic kinship model as

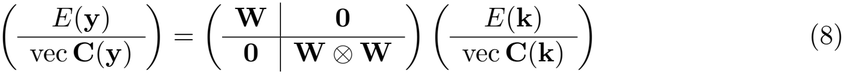

If **W** is a row vector, **y** is a scalar weighted sum of kin abundances and **C**(**y**) = *V* (**y**). See Caswell (2024) for finer details of prevalence calculations in stochastic models, and see Section 4.4.1 below for the extension to nonlinear transformations, such as dependency ratios.

When the kinship network is calculated for each of a number of groups, the mean and variance of **y** in each group provides the material necessary for partition of inequality among individuals (see Section 2.4).

### 2.3 Lifetime overlap with kin

Many of the interactions among kin in the kinship network require those individuals to be alive at the same time. The extent of the overlap of Focal with her descendants, ancestors, or lateral kin, is an important property of the network. It varies depending on the type of kin and the age of Focal at the point from which the overlap is measured. Caswell and de Vries (2025) showed how to calculate the mean and variance (and other moments) of lifetime (or any specified partial lifetime) overlap of Focal with any kind of kin. Inequality in kin overlap is an aspect of kinship inequality that has yet to be investigated.

The kin vector **k**(*x*) is an age-specific property of Focal. It is helpful to think of this, conceptually, as similar to age-specific fertility. In the case of fertility, two measures of lifetime reproduction are familiar. One is the total fertility rate (TFR): the average number of children a woman will have assuming that she lives through her reproductive years. The other is the net reproductive rate (NRR or *R*_0_): the average number of children (often female children per woman) a woman will have, recognizing that she may not live through her reproductive years and thus accounting for the distribution of her age at death. The kinship analogues of these indices are the total kin overlap (TKO) and the lifetime kin overlap (LKO).

Statistics of lifetime reproduction and healthy longevity are now routinely calculated using Markov chains with rewards (MCWR) (e.g., van Daalen and Caswell, 2017; van Daalen and Caswell, 2024; Caswell and Zarulli, 2018; Caswell and van Daalen, 2021). To apply the method to kin overlap one constructs an absorbing Markov chain transition matrix

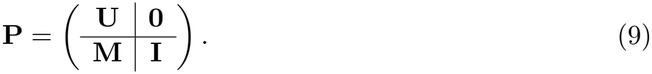

The entries of **P** are probabilities of survival to the next age (in the submatrix **U**) and of transition to death (in the submatrix **M**).

the fundamental matrix **N** = (**I** − **U**)^*−*1^.

At each age, Focal accumulates a random ‘reward’; in our case, a random number of kin. The reward is characterized by its moments (around the origin). We need only the first two moments; they are provided by the stochastic kinship model in Equation (7). They are incorporated into reward matrices giving the mean (**R**_1_) and second moments (**R**_2_) of the age-specific kin numbers:

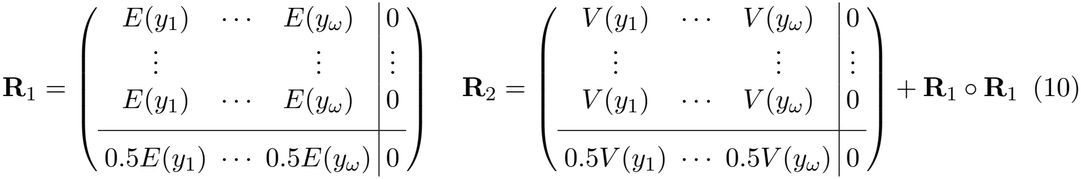

The final row of the matrices gives a partial reward for the transition to death, essentially assuming that death happens at the midpoint of the interval. The final column of zeros indicates that no rewards accrue after death. For details of the MCWR method, in several contexts, see van Daalen and Caswell (2017); Caswell and Zarulli (2018); Caswell and de Vries (2025).

Focal proceeds stochastically from age class to age class and eventually to death, accumulating a stochastic amount of overlap with each transition. The first and second moments, and the variance, of the lifetime accumulation are given by vectors ***ρ***_1_ and ***ρ***_2_,

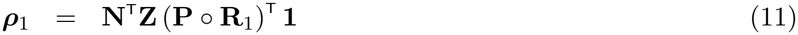

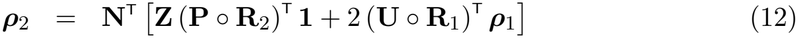

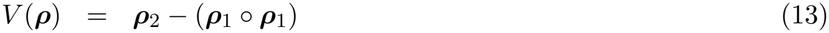

The units of kin overlap are individual-years. To obtain total kin overlap (TKO) instead of LKO, one would replace the survival probabilities in **U** with ones. Note that these lifetime kin inequalities can be calculated for any linear combination of abundances of any type of kin at any age or ages of Focal, for an appropriate choice of **W** in Equation (6).

### 2.4 Multifactor variance partitioning

A heterogeneous population is a mixture of groups with differing demographic rates. In such a population the distribution of some outcome (e.g., number of kin) is a mixture distribution. A basic probability theorem (the ‘law of total variance’) partitions the variance of a mixture distribution into within-group and between-group components (e.g., Frühwirth-Schnatter, 2006; Rényi, 1970, Section 5.6).

Consider a heterogeneous population composed of a mixture of groups, with the representation of those groups given by a probability distribution (the mixing distribution) ***π***. Let *ξ* denote some demographic outcome, such as the number of some type of kin at a specified age of Focal. The variance in *ξ* can be written as the sum of two components:

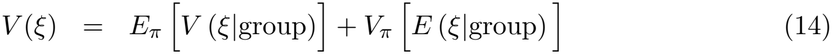

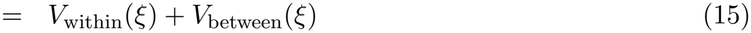

The within-group variance *V*_within_ is the mean of the variances within each group, weighted by the mixing distribution ***π***. The between-group variance *V*_between_ is the variance of the group means, again weighted by the distribution ***π***. The variance ratio

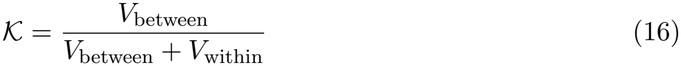

quantifies the proportion (or percentage, if multiplied by 100) of the variance that is due to between-group differences.

Two recent papers have shown how to partition inequality in a heterogeneous population that is a mixture stratified by factorial combinations of two or more factors (Caswell and van Daalen, 2025; Caswell, 2026*a*). Each combination of those factors is subject to its own rates. The between-group variance is partitioned into a set of contributions. For example, given two factors, A and B,

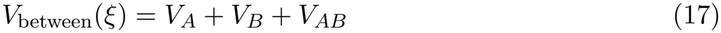

where

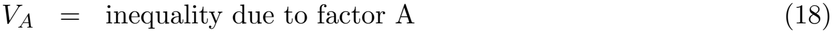

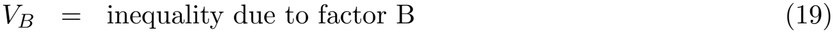

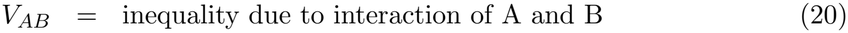

Each variance component is calculated from a marginal set of means and variances, weighted by the marginal mixing distribution. The mixing distribution can be chosen with great flexibility, but must have equal or proportional weight to each factor. For full details, see (Caswell and van Daalen, 2025; Caswell, 2026*a*).

Although the partition of variance is reminiscent of statistical ANOVA, this method is not the same as ANOVA, and ANOVA cannot be used to partition variance obtained from life table calculations (Caswell, 2026*a*, Section 4.5).

## 3 Case studies: two examples of kinship inequality

I present here two examples of the calculation of kinship inequality and the contribution of demographic factors to that inequality. The first examines inequality over time in Japan. Time is a frequent axis of comparison of kinship structures, especially over periods that encompass significant demographic transitions (e.g., Caswell, 2019; Jiang et al., 2023, 2025*b*), historical events, or future projections (e.g., Caswell and Song, 2021; Alburez-Gutierrez et al., 2023; Feng et al., 2025; Acosta et al., 2026). In the example here, we will partition inequality into contributions from the (dramatic) differences in demographic rates over time and from the stochasticity inherent in the development of the kinship network.

The second example shows how kinship inequality can be partitioned into contributions from two factors and their interactions. The example uses survival and fertility schedules from the United States over the time period 1960–2016 and for two races (white and black). Racial differences carry important demographic consequences; this analysis quantifies their contribution to kinship inequality.

### 3.1 Example 1: Kinship inequality in Japan over a demographic transition

One of the major axes of inequality in studies of kinship is time. Inequality among populations over a span of years is particularly interesting if that span encompasses an important demographic change. Examples include comparisons of Japan (1947 and 2019) and Slovakia (1950 and 2014) in Caswell (2019, 2020), comparisons of all countries of the world over sequences from 1950 to (projected) 2100 in Alburez-Gutierrez et al. (2023), comparison across demographic transitions in China, India, and Japan in Jiang et al. (2023), and across fertility declines of different speeds in Jiang et al. (2025*b*), and comparisons of kin available for dementia care in the U.S. and in all countries by Feng et al. (2024, 2025).

In this example, I explore kinship inequality in Japan in the years from 1947 to 2024. Over this period Japan went through a striking demographic transition in which life expectancy at birth increased and fertility declined (Figure 1).

**Figure 1:**
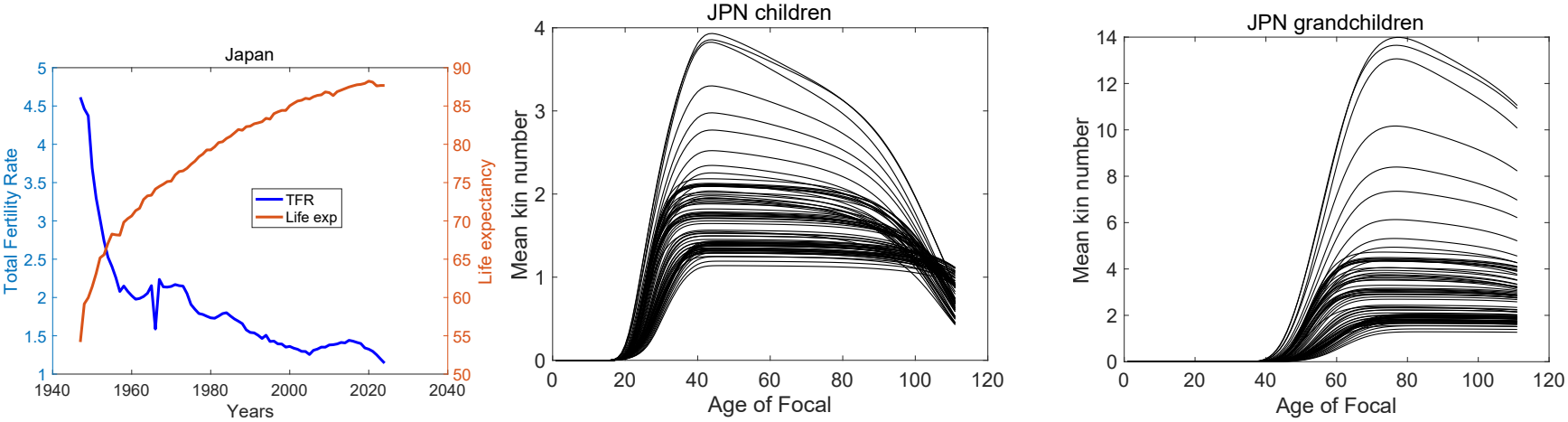
Left: Life expectancy at birth and total fertility rate (TFR) for Japan from 1947 to 2024. Center and right: Mean numbers of children and grandchildren under the conditions of each year.

This heterogeneity in demographic rates translates into inequality in the kinship networks associated with each year. Figure 1 shows the range across those years of mean numbers of children and grandchildren produced by that transition in demographic rates.^1^. Individuals living under the conditions defined by the years in this sequence will differ in their kinship networks. Some of this inequality is due to the difference between years, and some is due to the stochasticity inherent in the dynamics of kinship within a year. Because only one factor (years) is included, inequality is partitioned into *V*_between_ and *V*_within_ using Equation (15).

#### 3.1.1 Calculation

Survival matrices **U**_*i*_ and fertility matrices **F**_*i*_ were obtained from HMD (2025); HFD (2025), for *i* = 1, …, 78, corresponding to years 1947–2024. For each year, these matrices are incorporated into the stochastic kinship model, using the GKP factors to derive approximate kin of both sexes (for details see Caswell, 2022, Sect. 5.2). The model does not include temporal variation in rates, so the kin numbers are period values.

The model provides, for each kin type and each age *x*, the block-structured vector 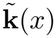 as given by Equation (3). As in Equation (6), the mean and variance of kin numbers are defined using a weight matrix **W**, of dimension 1 × *ω*, with ones in entries corresponding to the kin ages to be counted. Here I focus on total kin numbers, but there is no restriction on how the matrix **W** differentially weights age classes (see Section 4.4.1).

I will show results for three different measures of kin numbers: total numbers of kin (**W** is a matrix of ones), dependent kin (**W** has ones in ages 1–17 and 66–*ω* and zeros elsewhere), and working age kin (**W** has ones in ages 18–65 and zeros elsewhere).

Given the mean and variance of kin numbers, the variance partition proceeds by defining vectors of means and variances, **m** and **v**. The partition requires a choice of a mixing distribution, denoted by a probability vector ***π***. For this example, I choose a flat, or uniform, mixing distribution, with each year receiving the same weight (see Caswell 2023; Caswell and van Daalen 2025 and Caswell 2026*a*, Section 4.3 for extensive discussions of other options for mixing distributions).

The within-group variance due to stochasticity in Equation (15 is given by

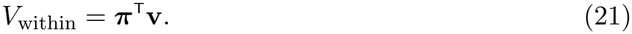

The between-group variance due to the differences in demographic rates over the transition is

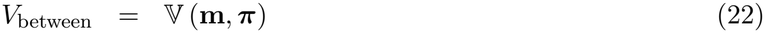

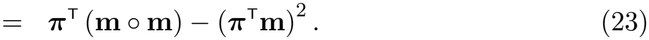

The function V(·, ·) defined by Equation (23) will be useful in further calculations.

#### 3.1.2 Results

Kinship inequality is a far richer and more varied quantity than is inequality in a single scalar quantity like longevity. We have measures of inequality in each type of kin (there are ten such types in the model here), in each aspect of kin (e.g., dependent or independent, healthy or not healthy, and so on), and at each age of Focal (as a trivial example, we can be quite certain that there is no inequality among 10-year olds in the number of their children, but expect there to be such inequality among 20-year olds). This richness poses challenges in how to display the results. I will show some possible displays, and for each collect the results for all kin types in a series of Appendices.

##### Inequality in numbers of kin

Results can be displayed by tabulating the variance partition, but this is only feasible for a few ages and types of kin. As an example, Table 1 shows the partition for children, grandchildren, siblings, and cousins, for several selected ages of 20, 40, and 60 years.The level of inequality varies among the types of kin and ages; among these 12 snapshots, the total inequality ranges from a low of 0 to a high of 31.33. Inequality in number of grandchildren is greater than inequality in the number of children (and, as we will see, it increases again to great-grandchildren). Inequality in number of lateral kin is greater than in these descendant kin; inequality in cousins is the greatest of the cases examined here.

**Table 1.** Inequality partition for kin numbers (children, grandchildren, siblings, and cousins) at selected ages of Focal, over the demographic transition in Japan from 1947 to 2024. NaN denotes ‘not a number’, the result of dividing zero by zero. Units of variance are individuals^2^.

| Children |  |  |  | Grandchildren |  |  |  |
| Age of Focal | 20 | 40 | 60 | Age of Focal | 20 | 40 | 60 |
|---|---|---|---|---|---|---|---|
| *V*<sub>between</sub> | 0.001 | 0.327 | 0.281 | *V*<sub>between</sub> | 0 | 0.000 | 3.464 |
| *V*<sub>within</sub> | 0.051 | 1.663 | 1.656 | *V*<sub>within</sub> | 0 | 0.017 | 2.607 |
| *V*<sub>total</sub> | 0.052 | 1.990 | 1.937 | *V*<sub>total</sub> | 0 | 0.017 | 6.072 |
| 𝒦 | 1.8% | 16.4% | 14,5% | 𝒦 | NaN | 3.1% | 57.1% |
| Siblings |  |  |  | Cousins |  |  |  |
| Age of Focal | 20 | 40 | 60 | Age of Focal | 20 | 40 | 60 |
| *V*<sub>between</sub> | 0.337 | 0.258 | 0.134 | *V*<sub>between</sub> | 24.01 | 22.86 | 13.87 |
| *V*<sub>within</sub> | 1.923 | 1.870 | 1.697 | *V*<sub>within</sub> | 7.31 | 7.27 | 6.46 |
| *V*<sub>total</sub> | 2.260 | 2.128 | 1.831 | *V*<sub>total</sub> | 31.33 | 30.10 | 20.33 |
| 𝒦 | 14.9% | 12.1% | 7.3% | 𝒦 | 77% | 76% | 68% |

A more complete picture of the sources of inequality is provided by the graphical display in Figure 2. For each type of kin, this figure shows inequality as a function of the age of Focal, partitioned into contributions of within-group stochasticity and between-group heterogeneity.

**Figure 2:**
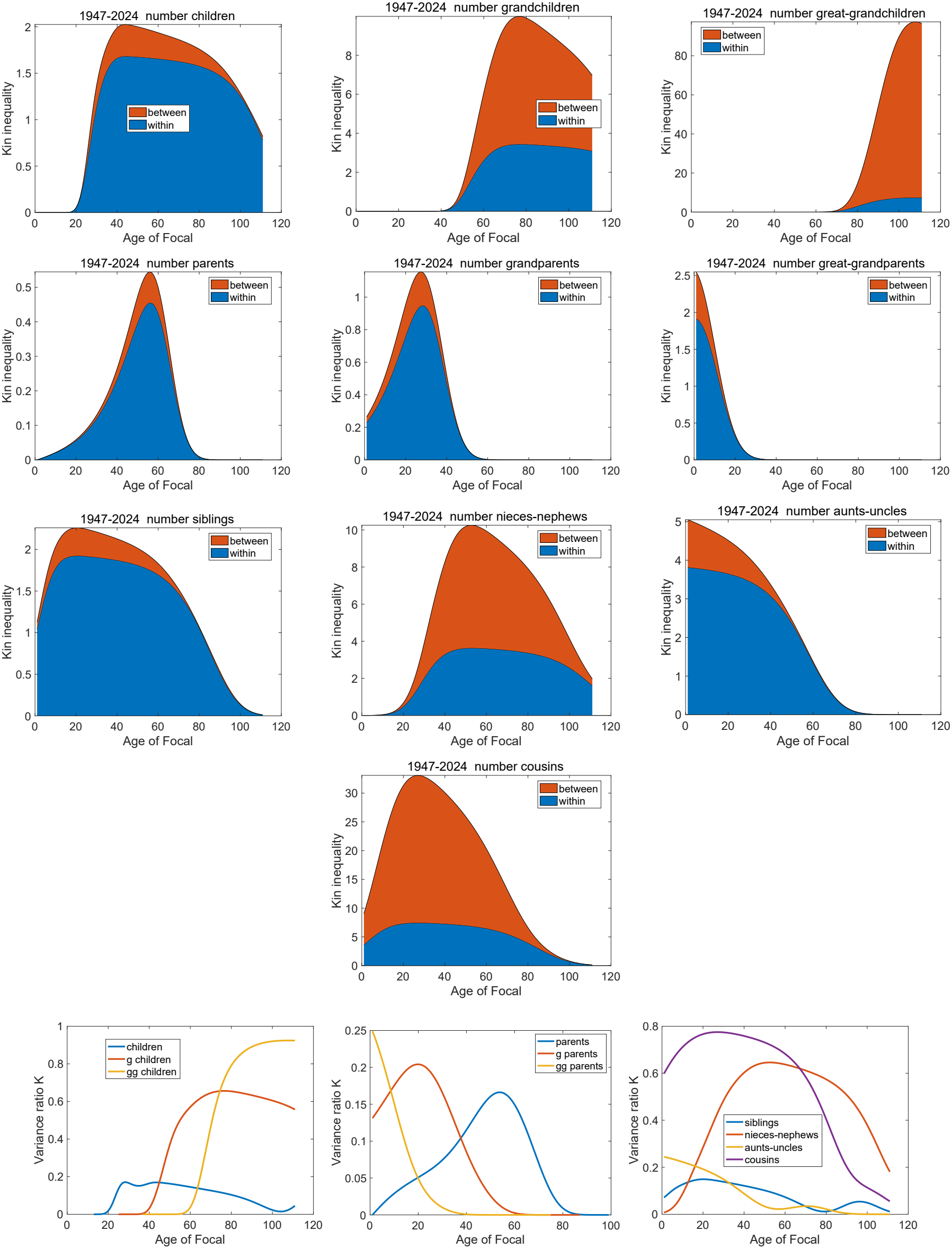
Above: Components of inequality in kin numbers for Japan, 1947–2024, as a function of the age of Focal. Below: variance ratio K as a function of the age of Focal. Note different y-axis scales.

Successive generations of descendants show increases in the extent of inequality from children to grandchildren to great-grandchildren. The contribution of heterogeneity also increases; the inequality in the number of great-grandchildren is almost entirely due to between-year differences.

The picture is different for inequality in the number of ancestors, which increases from parents to grandparents to great-grandparents. Most of that inequality, however, is due to within-group stochasticity. Inequality increases from siblings to nieces-nephews to cousins, with aunts-uncles falling in between.

Figure 2 also shows the variance ratio *K* as a function of the age of Focal, for each type of kin. This ratio reaches higher values here than has been reported for other demographic outcome. Kin that are accumulated over multiple generations (grandchildren, great-grandchildren, nieces-nephews, cousins) reach particularly high values of *K*. That is, when the differences in demographic rates are given longer to play out, they contribute more to the level of inequality. However, nowhere during the life of Focal does between-group heterogeneity account for all of the inequality. For most types of kin (children, parents, grandparents, great-grandparents, siblings, aunts-uncles), the stochasticity inherent in survival and reproduction is responsible for much of the inequality in kin numbers.

#### Inequality in lifetime overlap with kin

Kin overlap is a largely unexplored quantity, and inequality in overlap among groups even less so.^2^ A brief exploration of inequality in kin overlap is worthwhile. The calculations followed the methods of Section 2.3, producing the mean and variance of remaining LKO for each type of kin at each age of Focal. For each age *x* of Focal, this gives a mean LKO(x) and variances *V*_between_(*x*) and *V*_within_(*x*).

Table 2 gives the components of inequality in lifetime kin overlap and the variance ratio *K*, starting from age class 1. The total variance differs widely among kin types, from a low of 137 for inequality in overlap with great-grandparents to a high of 74,764 for inequality in overlap with cousins. Values of *K* range from 12% for overlap with great-grandchildren to 73% for overlap with great-grandparents.

**Table 2.** The components of inequality in lifetime overlap of Focal with each type of kin. Lifetime is calculated from age class 1. The variance ratio K is the percentage of total variance accounted for by heterogeneity among years. Units of variance in kin overlap are (individual-years)^2^.

| Kin | mean | *V*<sub>between</sub> | *V*<sub>within</sub> | *V*<sub>total</sub> | 𝒦(%) |
|---|---|---|---|---|---|
| children | 87 | 159 | 924 | 1084 | 14.7 |
| grandchildren | 77 | 887 | 2488 | 3375 | 26.3 |
| great-grandchildren | 24 | 177 | 1268 | 1445 | 12.3 |
| parents | 103 | 167 | 223 | 390 | 42.8 |
| grandparents | 102 | 283 | 166 | 449 | 63.0 |
| great-grandparents | 36 | 99 | 37 | 137 | 72.9 |
| siblings | 126 | 382 | 1017 | 1399 | 27.3 |
| nieces-nephews | 165 | 5717 | 5893 | 11609 | 49.2 |
| aunts-uncles | 187 | 818 | 1464 | 2281 | 35.9 |
| cousins | 454 | 49446 | 25318 | 74764 | 66.1 |

Table 2 shows inequality for LKO starting at birth. Figure 3 extends this to show the within-group and between-group components of variance in remaining LKO as a function of the age of Focal. If nothing else, these values demonstrate the flexibility of the calculation, but interpretation will, I expect, require additional explorations. It is, however, clear that inequality in kin overlap reflects both between-group heterogeneity and the stochastic operation of survival and fertility throughout the kin network, acting through the dependencies among the different kin.

**Figure 3:**
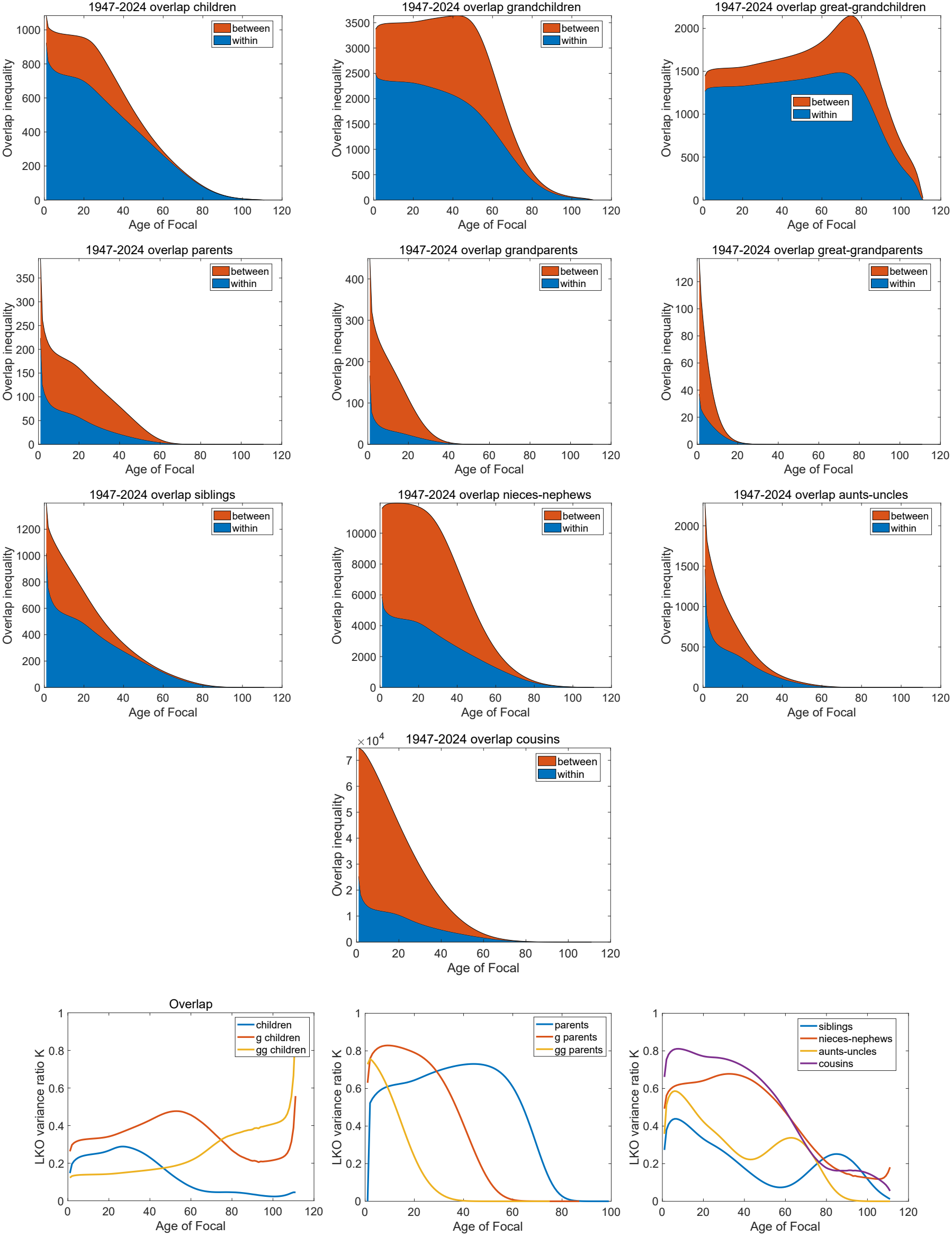
Above: Components of variance in remaining lifetime kin overlap (LKO) for Japan, as a function of the age of Focal. Below: variance ratio K for remaining LKO, as a function of the age of Focal. Note different y-axis scales.

### 3.2 Example 2: Interacting contributions of years and race to kinship inequality

The partition of inequality, measured by variance, has now been applied widely to demographic outcomes in which individuals are classified along a single dimension of heterogeneity. But we can now do better (Caswell and van Daalen, 2025; Caswell, 2026*a*) and there is no reason not to take advantage of this ability and examine kinship inequality as a function of multiple factors.

In the present example, I analyze the contributions of time variation and race to kinship in the U.S., over the period 1950–2017. This is intended as an example of the combination of methods used, not as a complete substantive analysis of U.S. kinship inequality.

In a recent paper, Feng et al. (2024) used the kinship model to analyze the availability of kin as potential dementia caregivers in the U.S., using data from 1917 to 2016, and projected trends to 2060. They compared White and Black populations because racial differences in kinship structure (and dementia caregiving needs) are known to exist. For details of the sources of the relevant mortality and fertility schedules, see Feng et al. (2024).

Here I restrict attention to the period 1950–2016. This period saw marked changes in both survival and fertility for both racial groups (Figure 4). Life expectancy for both racial groups increased almost linearly, with a lifespan advantage for White, as compared to Black, of about 9 years in 1960, decreasing to about 5 years by 2017. Fertility for the two racial groups declined, in parallel, from 1960 about 1980. After 1980 fertility for both groups has fluctuated without any clear trend. However, the TFR values for White and Black converged from about 2000 to 2017. This represents an interaction that might, perhaps, be apparent in kinship inequality as well.

**Figure 4:**
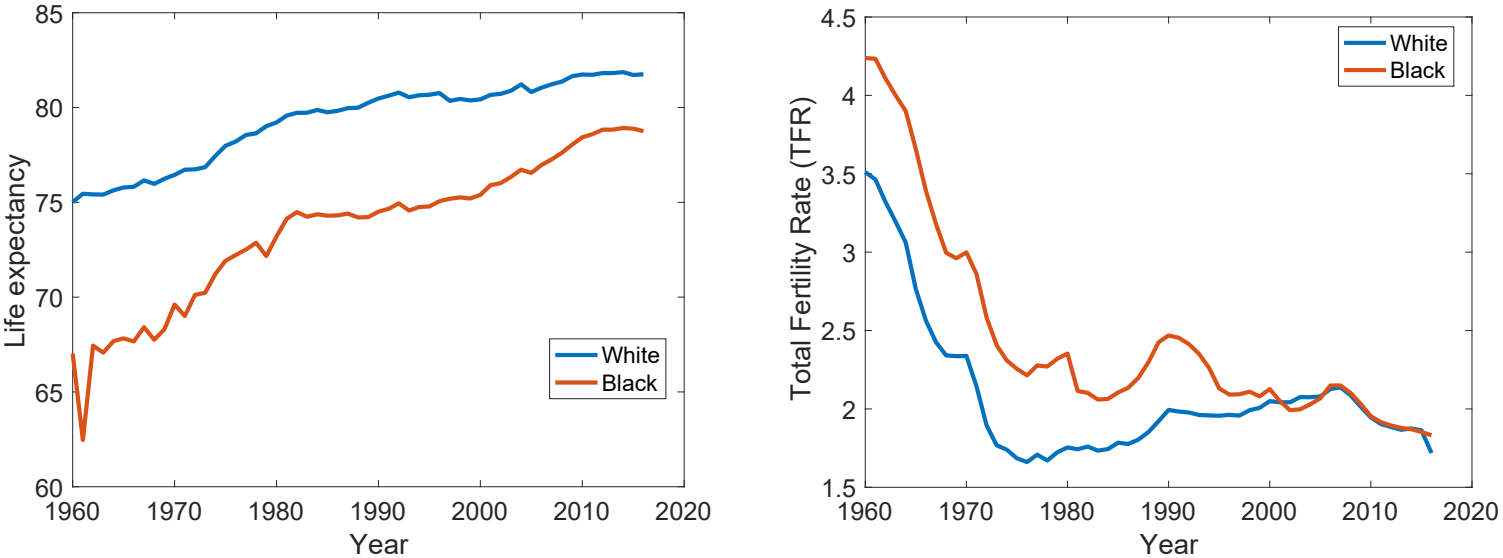
Left: Life expectancy at birth for white and black females, U.S., 1950–2017. Right: Total fertility rate (TFR) for white and black females, U.S., 1950–2017. Data from Feng et al. (2024).

#### 3.2.1 Calculation

The partition of inequality follows the protocol given by Caswell and van Daalen (2025) and Caswell (2026*a*). We define the factors A (years, from 1 to 57) and B (races; 1 = White; 2 = Black). The basic demographic information consists of sets of survival and fertility matrices **U**_*a,b*_ and *F*_*a,b*_ for *a* = 1, …, 57 and *b* = 1, 2. The stochastic kinship model of Equation (4) provides the mean and covariance of the age distribution of each type of kin at each age of Focal,

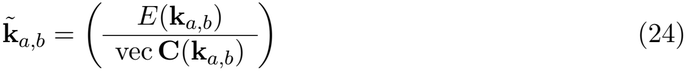

Focusing on the number of kin, we use the matrix of ones **W**, of dimension 1 × *ω* to compute the means and variances, applying Equation (7) to each year-race combination.

For each age *x* of Focal, collect these means and variances into arrays **M** and **V**, where

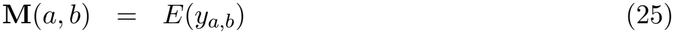

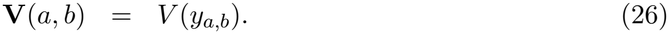

for *a* = 1, …, 57 and *b* = 1, …, 2.

Define a mixing distribution array **Π**, where (for the flat mixing considered here)

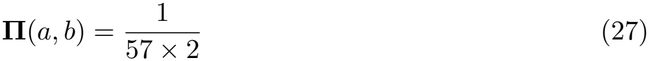

For construction of other kinds of mixing distributions, see Caswell (2026*a*).

The within-group inequality is

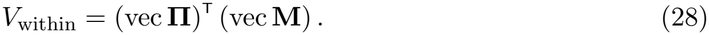

The between group inequality is obtained by treating all categories (57 × 2 = 214 of them in this case) as groups,

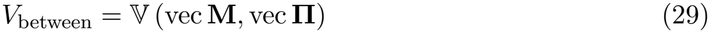

To obtain the contributions of each factor to the kinship inequality, create marginal mixing and marginal mean distributions

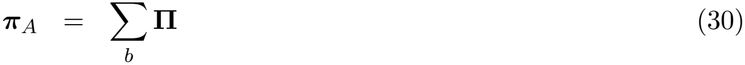

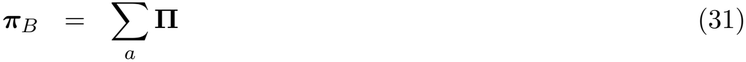

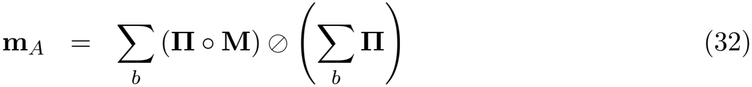

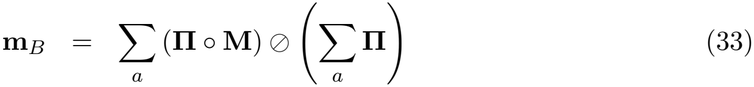

In terms of these marginals, we get the inequality components

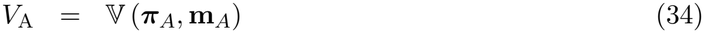

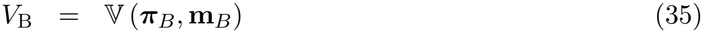

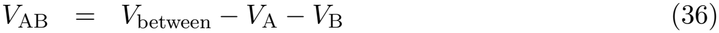

This approach generalizes directly to any number of factors.

#### 3.2.2 Results

The analysis of two factors yields more components of inequality than does one factor (four components instead of two). The number of components goes up rapidly with the number of factors (Caswell, 2026*a*). Table 3 corresponding to Table 1, shows the components of inequality in numbers of children, grandchildren, siblings, and cousins, at several selected ages of Focal.

**Table 3.** Inequality partition for numbers of selected kin types (children, grandchildren, siblings, and cousins) at selected ages of Focal, for the U.S. population over time and between races. Demographic data from Feng et al. (2024). Units of variance are individuals^2^.

| Children |  |  |  | Grandchildren |  |  |  |
| Age of Focal | 20 | 40 | 60 | Age of Focal | 20 | 40 | 60 |
|---|---|---|---|---|---|---|---|
| *V*<sub>A</sub> years | 0.01 | 0.22 | 0.22 | *V*<sub>A</sub> years | 0 | 0.05 | 4.86 |
| *V*<sub>B</sub> races | 0.01 | 0.02 | 0.02 | *V*<sub>B</sub> races | 0 | 0.05 | 0.61 |
| *V*<sub>AB</sub> year×race | 0.00 | 0.02 | 0.02 | *V*<sub>AB</sub> year×race | 0 | 0.02 | 0.31 |
| *V*<sub>within</sub> | 0.34 | 2.05 | 2.06 | *V*<sub>within</sub> | 0 | 0.42 | 4.14 |
| *V*<sub>total</sub> | 0.37 | 2.31 | 2.31 | *V*<sub>total</sub> | 0 | 0.54 | 9.91 |
| 𝒦 | 8.1% | 11.5% | 11.0% | 𝒦 | NaN | 22.7% | 58.3% |
| Siblings |  |  |  | Cousins |  |  |  |
| Age of Focal | 20 | 40 | 60 | Age of Focal | 20 | 40 | 60 |
| *V*<sub>A</sub> years | 0.24 | 0.23 | 0.13 | *V*<sub>A</sub> years | 24.07 | 26.61 | 17.81 |
| *V*<sub>B</sub> races | 0.02 | 0.02 | 0.00 | *V*<sub>B</sub> races | 1.80 | 1.91 | 0.73 |
| *V*<sub>AB</sub> year×race | 0.02 | 0.01 | 0.01 | *V*<sub>AB</sub> year×race | 1.65 | 1.84 | 0.91 |
| *V*<sub>within</sub> | 2.36 | 2.31 | 2.00 | *V*<sub>within</sub> | 10.28 | 10.68 | 9.13 |
| *V*<sub>total</sub> | 2.64 | 2.56 | 2.13 | *V*<sub>total</sub> | 37.81 | 41.04 | 28.59 |
| 𝒦 | 10.7% | 10.0% | 6.7% | 𝒦 | 72.8% | 74.0% | 68.1% |

Although the populations and the factors differ between the two example here, the qualitative patterns are similar. Kinship inequality is greater when the differences between years and races have the opportunity to be expressed in more generations (grandchildren compared to children, cousins compared to siblings). Inequality reaches its maximum expression in cousins. The variance ratio *K* is highest for cousins, with more than 2/3 of the inequality resulting from heterogeneity in times and races. As is true for inequality in longevity (Caswell, 2026*a*), the contribution of the two-way interaction is orders of magnitude smaller than the main effects of those two factors.

Figure 5 shows, in graphical form, the within-group and between-group components of inequality for all kin types, as a function of the age of Focal (the left column of the figure). The right column shows the three between-group components (years, race, and year×race). Figure 6 shows the variance ratio *K* for each kin type, as a function of the age of Focal. The ratio increases to higher levels with each generation (children, grandchildren, and great-grandchildren) of descendants. The ratio is reaches higher values for great-grandparents than for other types of ancestors. It reaches higher values for cousins than for nieces-nephews; both of those kin reach higher values than do siblings or aunts-uncles.

**Figure 5:**
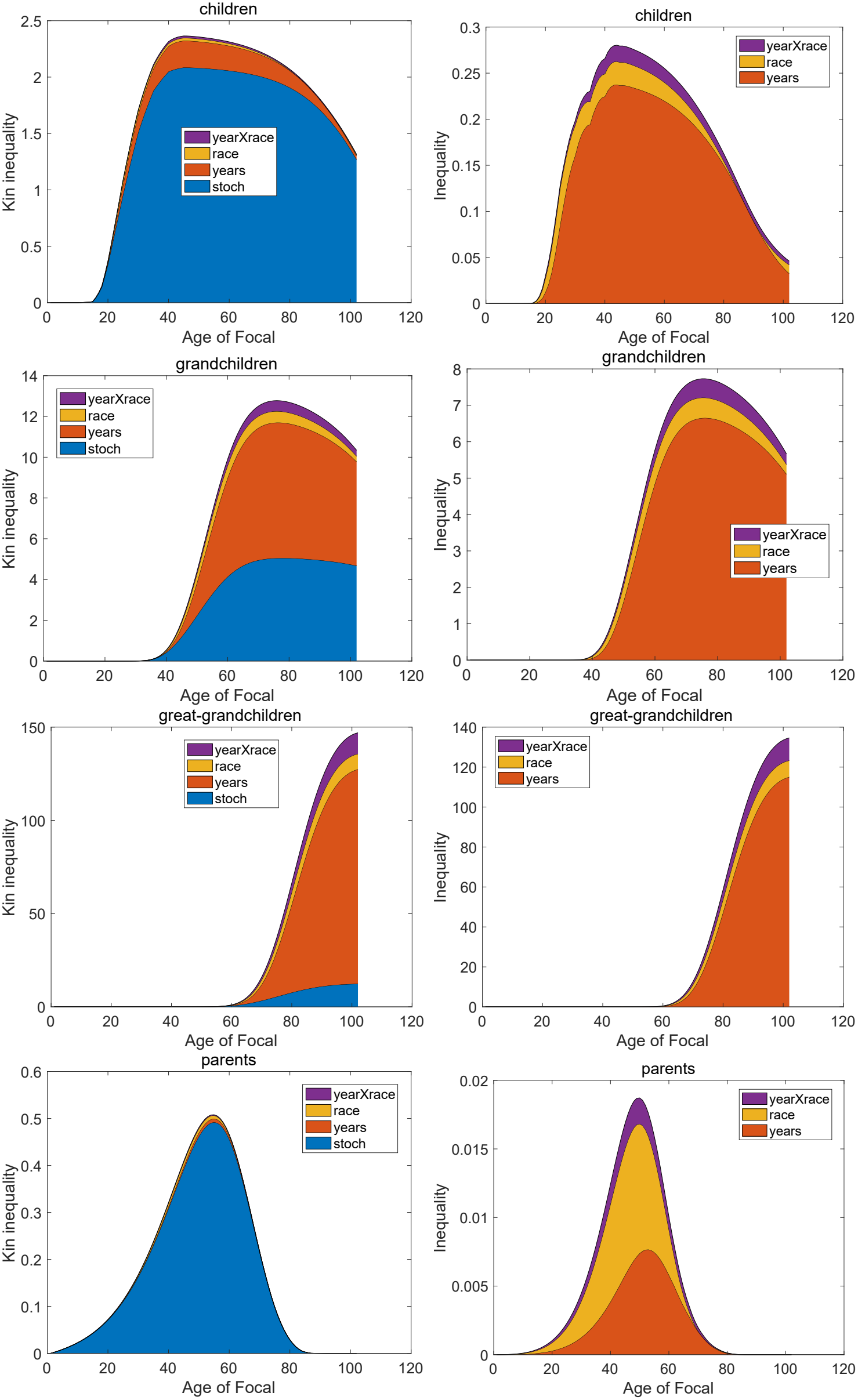
**Part 1**. Components of inequality in age-specific kin numbers, as a function of the age of Focal. Left column: components due to years, race, interaction, and stochasticity. Right column: the between-group components due to years, race, and the year× race interaction.

**Figure 5:**
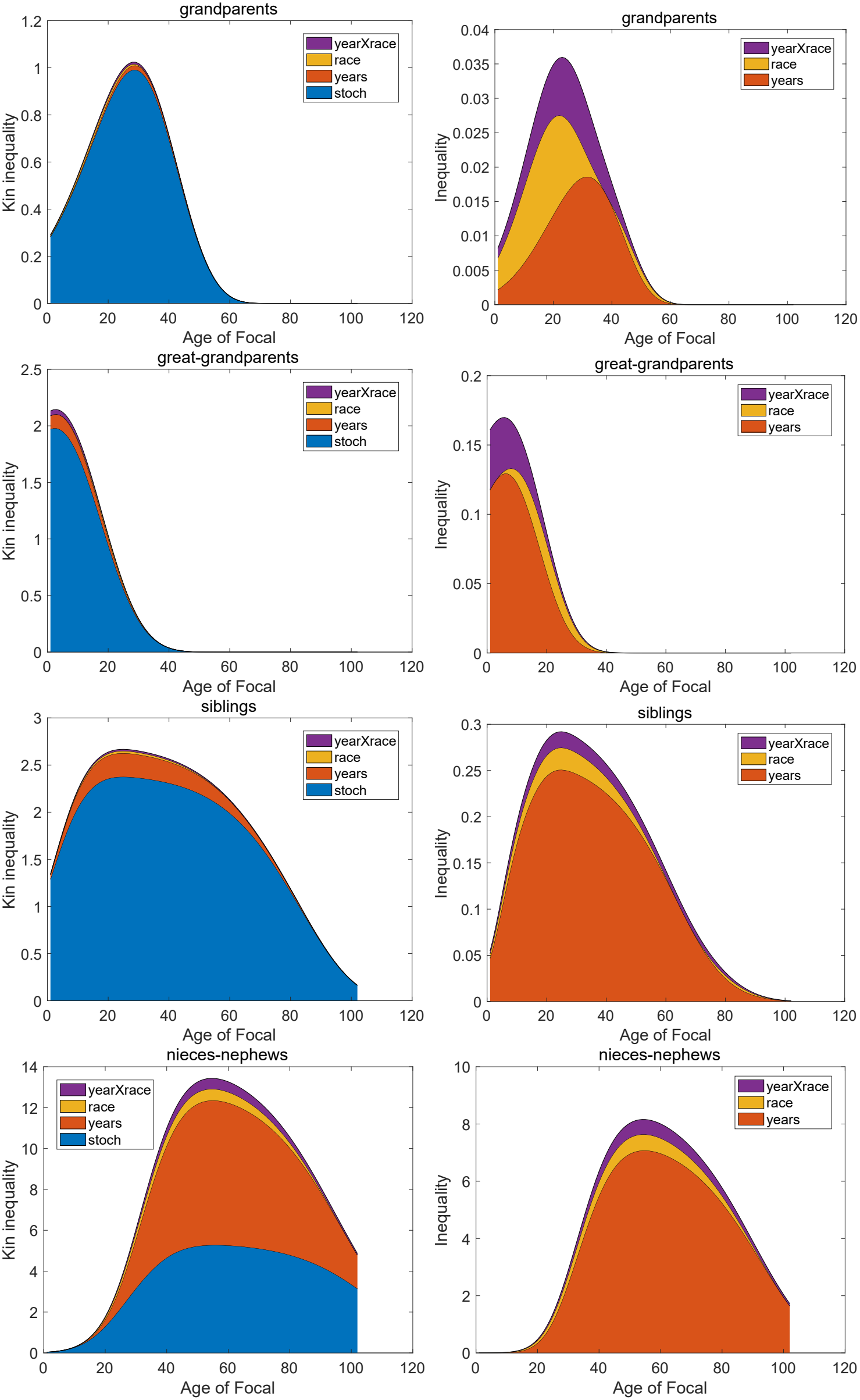
**Part 2**. Components of inequality in age-specific kin numbers, as a function of the age of Focal. Left column: components due to years, race, interaction, and stochasticity. Right column: the between-group components due to years, race, and the year× race interaction.

**Figure 5:**
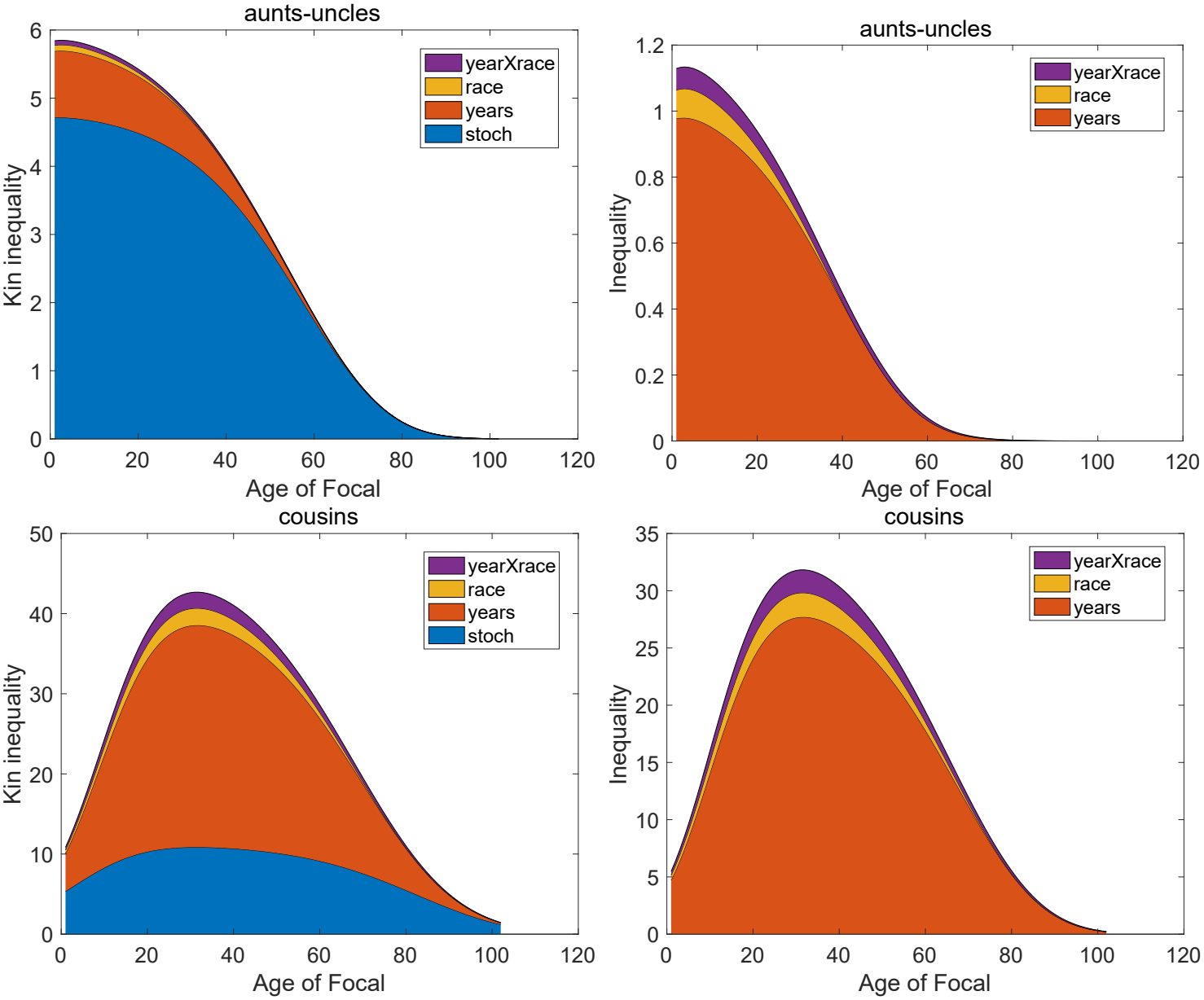
**Part 3**. Components of inequality in age-specific kin numbers, as a function of the age of Focal. Left column: components due to years, race, interaction, and stochasticity. Right column: the between-group components due to years, race, and the year× race interaction.

**Figure 6:**
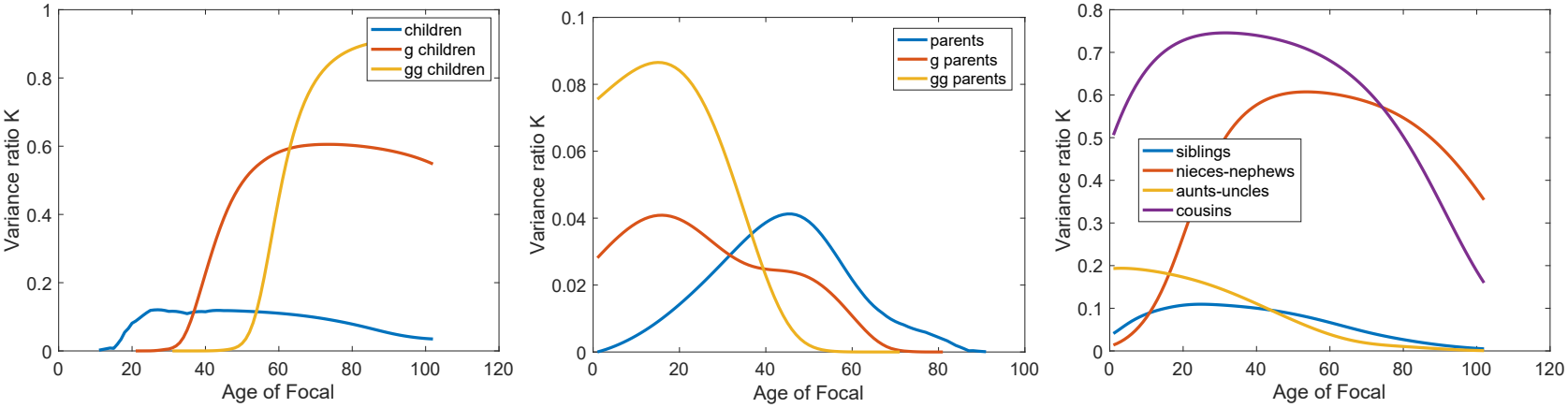
Variance ratios for the types of kin, as functions of the age of Focal.

## 4 Discussion

The methods presented here apply to any dimension of kinship inequality, across any number of factors. The two examples presented show only some of the variety that arises across ages, types of kin, and factors. Figure 7 summarizes the flow of calculations from the stochastic kinship model to interpretable variance components. The stochastic model produces the expected kin vector and its covariance structure, for each type of kin and across all ages of Focal. A chosen variable of interest can then be expressed in several ways. Weighted numbers of kin are obtained through a linear transformation of the kin vector. Ratios of those numbers compare different age classes (see more on this in Section 4.4.1 below). Uncertainty in parameter estimates can be treated as a type of heterogeneity, and the inequality resulting from that heterogeneity calculated. The output of the kinship model also produces the reward matrices necessary for the MCWR analysis of inequality in lifetime kin overlap.

**Figure 7:**
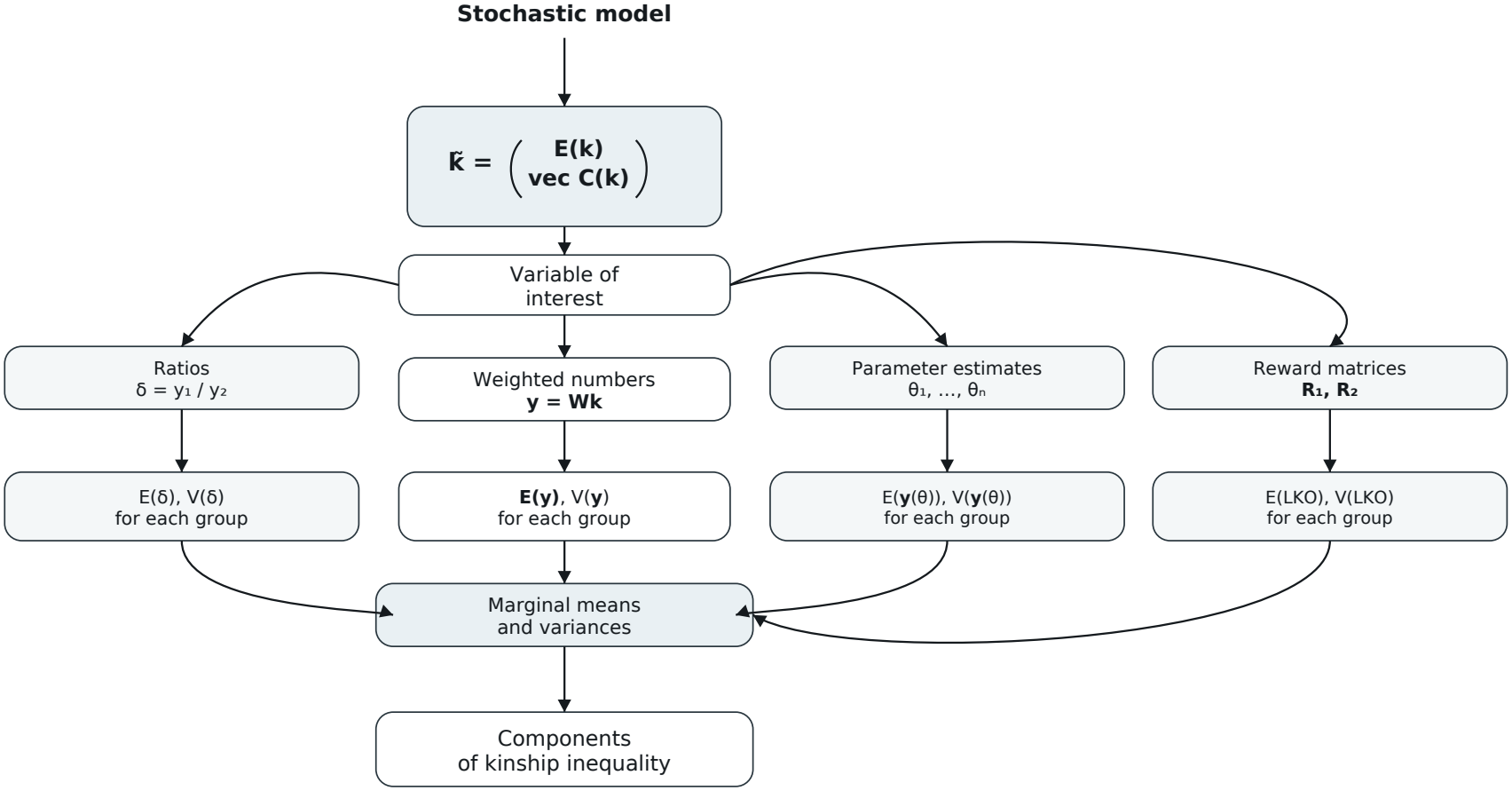
The flow of calculations from the stochastic kinship model to the components of kinship inequality. If the figure looks asymmetrical, that is just because there is room for more choices of variables.

For each of these outcomes (and more), the kinship model produces an expected value and a variance within each group in a heterogeneous population. These group-specific moments are then combined to obtain marginal means and variances for each factor combination, separating variation associated with group composition, parameter uncertainty, stochasticity, or other sources of heterogeneity. The final stage decomposes the resulting overall variance into components of inequality due to multiple factors, stochasticity, parameter uncertainty, and interactions.

‘Kinship inequality’ is not a unitary thing. It must be defined more closely for specific questions, and can be examined through several meaningful summaries of the underlying stochastic system, with each summary retaining a transparent connection to the model from which it was derived.

### 4.1 The examples

The two examples presented here were chosen to show how single- and multi-factor studies can reveal sources of inequality. In the example of the demographic transition in Japan, peak inequality is highest for great-grandchildren, then cousins, nieces-nephews and grandchildren. For these kin types, Focal sees the outcome of several generations of reproduction, which amplifies the effect of between-group differences.

The amount of inequality and its partition into within-year and between-year components vary widely across ages of Focal. Some of this variation is trivial (e.g., there can be no inequality in the numbers of children at ages of Focal prior to the age of first reproduction). But some reflects the combined action of survival and fertility over age across the entire linked set of kin in the network.

In these examples within-group stochasticity almost always makes a major contribution to inequality, especially to inequality in numbers of children, siblings, aunts-uncles, and ancestors included. The between-group differences in expected kinship structures fail to capture all the inequality in kinship that individuals experience.

When inequality is integrated over age to obtain lifetime kin overlap (LKO), inequality is greatest for overlap with cousins and then nieces-nephews, with lower values for all other kin types. In general, it seems that between-group inequality makes a greater contribution to LKO than it does to inequality in kin numbers. Of course, it is unknown whether this is a general pattern.

Turning to the two-factor example from the U.S., both years and race contribute to kinship inequality both as individual effects and through interactions. In this comparison, inequality due to years contributes much more than does inequality due to race.^3^ As with the example of Japan, within-group stochasticity makes significant contributions; those contributions decline from children to great-grandchildren, from siblings to nieces-nephews, and from aunts-uncles to cousins.

Focusing on the between-group inequality (Figure 5, right column) shows the the contribution of years is the largest, except in the case of parents and grandparents, in which race also makes a large contribution. The year×race interaction is much smaller.

### 4.2 Heterogeneity and stochasticity as sources of inequality

Does individual stochasticity matter? Does it contribute to kinship inequality? Yes. Look at all the figures and the balance between the red and the blue areas. Only looking between group means misses a major source of inequality.

The stochasticity in analyses of lifespan inequality operates within the lifetime of an individual to produce within-group variance. The within-group variance in the kinship model starts with individual stochasticity, but extends that across generations (e.g., children, grandchildren, great-grandchildren). This gives the opportunity for differences in demographic rates to be amplified and to make large contributions to kinship inequality, and is reflected by the values of *K* found here for some types of kin. They are much larger than those typical of inequality in longevity or LRO.

### 4.3 Measures of inequality

Kinship inequality encompasses differences among individuals within populations (due to the stochastic operation of mortality and fertility) and between groups that are heterogeneous in respect to one or more factors. To explore the balance between heterogeneity and stochasticity, as contributions to kinship inequality, requires a measure of inequality that can be partitioned into contributions of each. It is well known that two families of inequality measures can be partitioned in this way: those based on variance and those based on entropy measures, such as the Thiel index (e.g., Van Raalte and Caswell, 2013; van Raalte et al., 2012). This paper uses the variance; developing the multifactor versions of entropy decomposition remains an open research problem. In a study of lifespan inequality and education differences, van Raalte et al. (2012) report qualitatively similar results for the partition of the Thiel index and the variance.

Because economists often confront variables measured on different scales (income in different currencies) they are concerned that the variance is not scale-invariant (Jenkins and van Kerm, 2011). That is, rescaling the variable by multiplying by a constant *c* multiplies the variance by *c*^2^. This is less of a concern in demography where units of measurement are relatively standard (e.g., longevity in years, fertility in children, kinship in numbers of relatives).

### 4.4 Extensions of the analysis

The methods given here invite extensions that may expand the reach of the analysis. Some of these are given here; they are open research problems.

#### 4.4.1 Inequality of what?

##### Nonlinear outputs and dependency ratios

The linear combinations of kin numbers implemented in the matrix **W** can be extended to any kind of weighted kin abundance, including prevalences of health conditions, economic activity and (un)employment, or family structures (see Caswell (2024) for the finer details of prevalence calculations for stochastic models).

Ages are commonly divided into dependent (often either young or old) and non-dependent (often called working) classes because of the importance of transfer of resouces between these groups. Suppose that, out of 6 age classes, ages 1—3 are young dependent and ages 4–6 are working age, and write

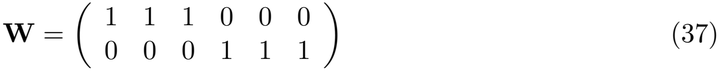

Then

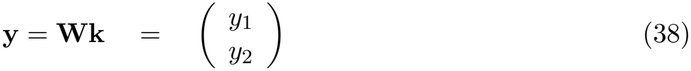

where *y*_1_ is the number of dependent kin and *y*_2_ the number of working age kin.

Nonlinear functions of the kin numbers, such as dependency ratios, are calculated from **y** (e.g., Feng et al., 2024, 2025; Jiang et al., 2025*a*). Partitioning inequality of the dependency ratio requires the means and variances of *δ*. These statistics usually require series approximations (Caswell, 2024).

Consider the dependency ratio,

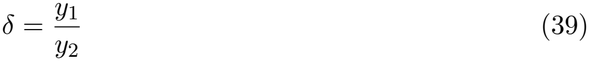

where *y*_1_ and *y*_2_ are numbers of dependent and working-age kin. Because the ratio is a nonlinear function, the mean of *δ* is not the ratio of the means of *y*_1_ and *y*_2_. Caswell (2024, Sect. 5.3 and Appendix B.3) gives results for the mean and variance of *δ* in terms of the means, variances, and covariances of *y*_1_ and *y*_2_,

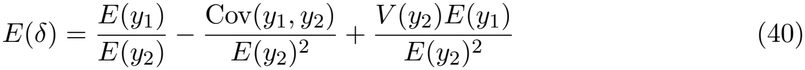

and

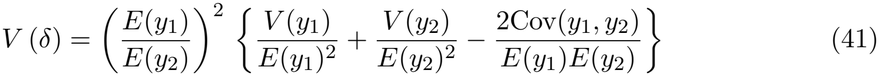

(drawing on results of Johnson et al. 1993, p. 55, Stuart and Ord 1987, Sec. 10.5 for non-negative variables). Note that even if *y*_1_ and *y*_2_ are uncorrelated, the mean dependency ratio *E*(*δ*) is not given by the ratio of the mean kin numbers.

These results give the statistics of the kin dependency ratio in a single population. If the analysis is extended to a set of *N* groups with mixing distribution ***π***, the calculations would be repeated for each group, and

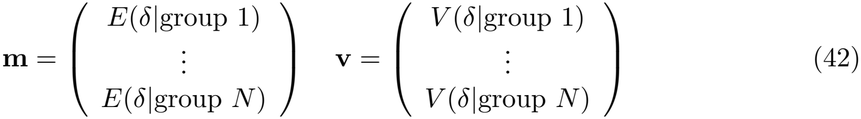

from which

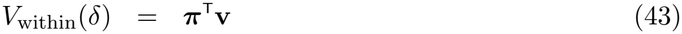

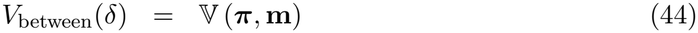

where ***π*** is a mixing distribution. This extends naturally to multifactor study designs.

##### Covariance and inequality

An intriguing but (as far as I know) unexplored extension would be to examine the covariance, not the variance, as a measure of inequality. If the weight matrix **W** is of dimension *m* × *ω*, then Equation (7) produces a *m* × 1 vector of means and a *m* × *m* covariance matrix. The law of total covariance, of which the law of total variance in Equation (15) is a special case, says that the covariance can be partitioned into within-group and between-group components,

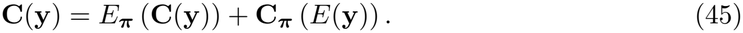

Economists have explored this to quantify multivariate inequality and poverty (e.g. Hajdu, 2021). Applications to kinship would be worth exploring.

#### 4.4.2 Aggregating types of kin

The types of kin at the basis of the model can be aggregated in various ways. It has standard to combine younger and older sisters, nieces through older and younger sisters, aunts older and younger than mother, and cousins through older and younger aunts. But other groupings may be of interest. Feng et al. (2025, Supplementary) aggregated kin by degree of relatedness. Jiang et al. (2025*a*) aggregated kin into nuclear, lineal, and collateral groups.

Suppose that the mean and covariance of kin type *i* within the aggregation are given by 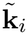. Then if the kin types are independent,

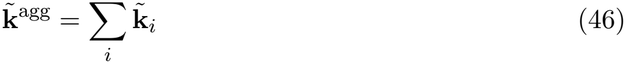

and the mean and covariance of the aggregated kin are available in 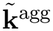 to calculate the means and variances of linear or nonlinear outputs. There is, alas, no reason to expect that the kin types at any age of Focal are uncorrelated, because the initial conditions (and hence the dynamics) of kin of one type may involve kin of another type. In the absence of information on covariances among kin types, the best we can do is to assume independence and work with the aggregated kin types keeping the assumption in mind.^4^

#### 4.4.3 Extending the demographic processes

The model here is age-classified and time-invariant, and considers only living kin. The analysis can be extended to multistate and the time-varying versions of the model (Caswell, 2020; Caswell and Song, 2021); this would provide additional dimensions of kinship inequality to explore. Incorporating deceased kin (Caswell et al., 2023) into the stochastic model would make it possible to analyze inequality in the experience of bereavement.

##### Male and female kin

The model used here provides an approximation to numbers of kin of both sexes, but does not project the sexes separately. An explicitly two-sex version of the model (Caswell, 2022), in which

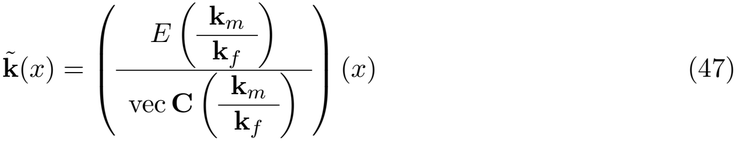

would be relevant to analyzing unequal burdens of family care between the sexes.^5^

##### Living and dead kin

Bereavement can be studied by partitioning the kin vector into living and dead kin, replacing the male and female kin in Equation (47) with living and dead kin **k**_*L*_ and **k**_*D*_. The projection matrices **Ũ** and 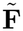 for deterministic projection of living and dead kin are

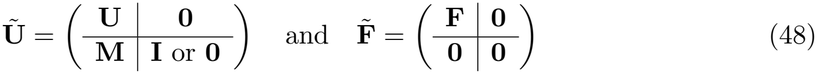

(Caswell et al., 2023, Sect. 2). Living kin survive according to **U** and new recruits arrive according to **F**. The matrix **M** describes the transitions from living kin to dead kin, classified by age at death and, if desired, cause of death. The zeros guarantee that the dead do not come back to life and are not produced by reproduction.

These matrices appear in the deterministic model for the mean kinship network. If they were incorporated into the stochastic model as in Equation (4) the result would permit a detailed analysis of inequality in bereavement.

##### Beyond biological kin

As with all the iterations of the kinship model to date, only biological kin are accounted for. Affinal kin are important parts of Focal’s life, but they are not yet incorporated into the matrix kinship model. Adhikari et al. (2026) have incorporated some types of affinal kin in their analysis of kinship inequality in India by using the prevalence of the status of being married and co-residing with a spouse. Extending this approach is an interesting open research problem.

##### Choice of the mixing distribution

The mixing distribution is a critical part of inequality analysis in heterogeneous populations. The example calculations here have used a flat, or uniform, mixing distribution, in which each factor combination is given equal weight. An alternative is to weight each factor combination proportional to its population size. For multifactor variance partitioning the mixing distribution must be of rank one, so that they can be constructed from their marginal distributions (Caswell and van Daalen, 2025, Eq. 32). The interpretation of mixture distributions is discussed at length in **?**, Section 4.3.

#### 4.4.4 Parameter estimation uncertainty

The partition of inequality into its components here is based on stochasticity in the operation of birth and death rates. It says nothing about the uncertainty inherent in the process of estimating those rates. The United Nations World Population Prospects now incorporates uncertainty into its projections using Bayesian methods (Raftery et al., 2012), and these have been used in kinship analyses to examine projected properties of the kinship network (Alburez-Gutierrez et al., 2023; Jiang et al., 2025*a*).

Combining the uncertainty in our estimates with the stochastic kinship model gives a picture of how both of those sources contribute to our uncertainty in the kinship network. Doing so across heterogeneity in one or more dimensions is an exciting open research question.

Suppose that we have an estimation procedure (e.g., maximum likelihood) that gives a probability distribution *f* (*θ*) for the estimates 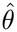 of a parameter *θ*. It doesn’t matter for our purposes what kind of a parameter *θ* is, only that given a value of *θ*, the stochastic kinship model gives the block-structured kin age distribution

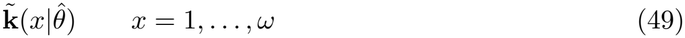

Drawing a sample of *N* values from the distribution of 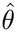 and calculating kin numbers for each, 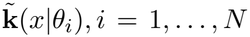 gives a distribution for 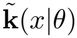 that captures the uncertainty in the value of 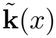 produced by the uncertainty in the estimates. For each sampled value of *θ*, calculate the mean and variance of an output *y* from 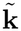 using Equation (8). This yields the vectors

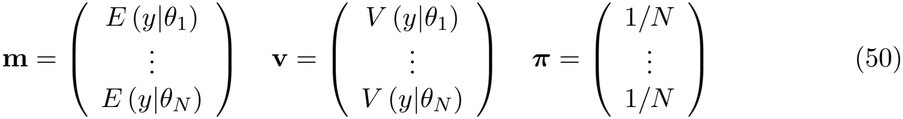

from which Equations (21) and (23) provide

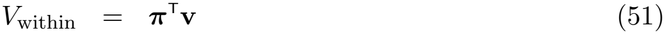

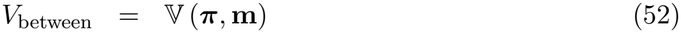

In this scenario, *V*_between_ measures the uncertainty in *y* due to our uncertainty about the value of *θ. V*_within_ is the variance produced by the stochastic processes of survival and fertility for a fixed value of *θ*. To appreciate the difference between these sources of variance, note that increasing the sample size of the data from which *θ* is estimated will shrink the distribution of 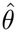. In the limit of infinite sample size, 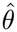 would be known perfectly and *V*_between_ = 0. In contrast, increasing the sample size has no effect on the stochasticity operating within the kinship network.

This defines the uncertainty in *y* within a single homogeneous population. Things get very interesting when this partition of variance is repeated across a set of groups, *g* = 1, …, *G* (e.g., countries). The result is a hierarchical study design; these are explored in detail in Caswell (2026*b*). The groups differ in some parameter *θ*. Within each group there is a distribution of estimates 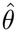, for each one of which the mean and variance of some dependent variable *y* can be calculated. The overall variance in *y* is partitioned into within-group and between-group components. The within-group variance within each group is partitioned into within-parameter and between-parameter components. The result is

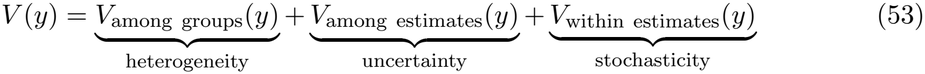

This creates an inequality that incorporates heterogeneity, stochasticity, and parameter uncertainty. Alburez-Gutierrez et al. (2023) and Jiang et al. (2025*a*) use the posterior distribution of parameter estimates U.N. World Population Prospects as measures of uncertainty that could be analyzed in just this way.

## 5 Conclusion

Something has been missing from the analysis of kinship inequality. The combination of the stochastic model for the kinship network, the stochastic MCWR model for lifetime experience of kin, and the multifactor method for partitioning inequality fill in some of that missing insight. Figure 7 outlines process for the three examples shown here. Many more are possible, following the same approach. The possibilities for analysis will hopefully inspire the formulation of new questions about kinship inequality that we now have the ability to answer.

## 6 Acknowledgements

The models on which this analysis rests were developed in collaborations with Silke van Daalen, Lotte de Vries, Xi Song, Kai Feng, Sha Jiang, Diego Alburez-Gutierrez, Ivan Williams, Ashton Verdery, Virginia Zarulli. Support in the early stages of this project came from the European Research Council through the European Union’s Horizon 2020 research and innovation program under ERC Advanced Grant 788195 (FORMKIN).

## A Japan: mean kin numbers across years

**Figure A-1:**
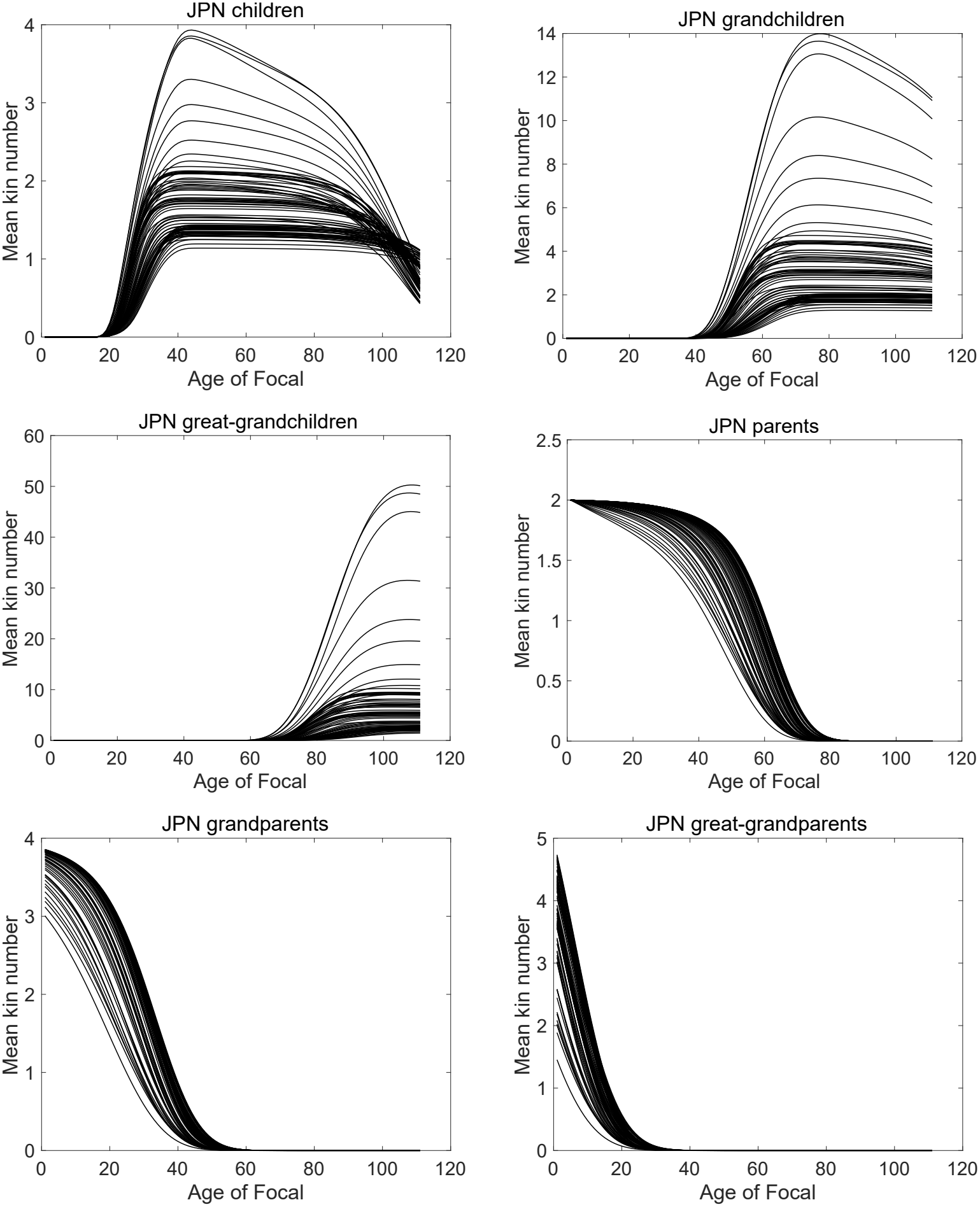
**Part 1**. Mean kin numbers for Japan over the demographic transition: children, grandchildren, great-grandchildren, parents, grandparents, great-grandparents.

**Figure A-1:**
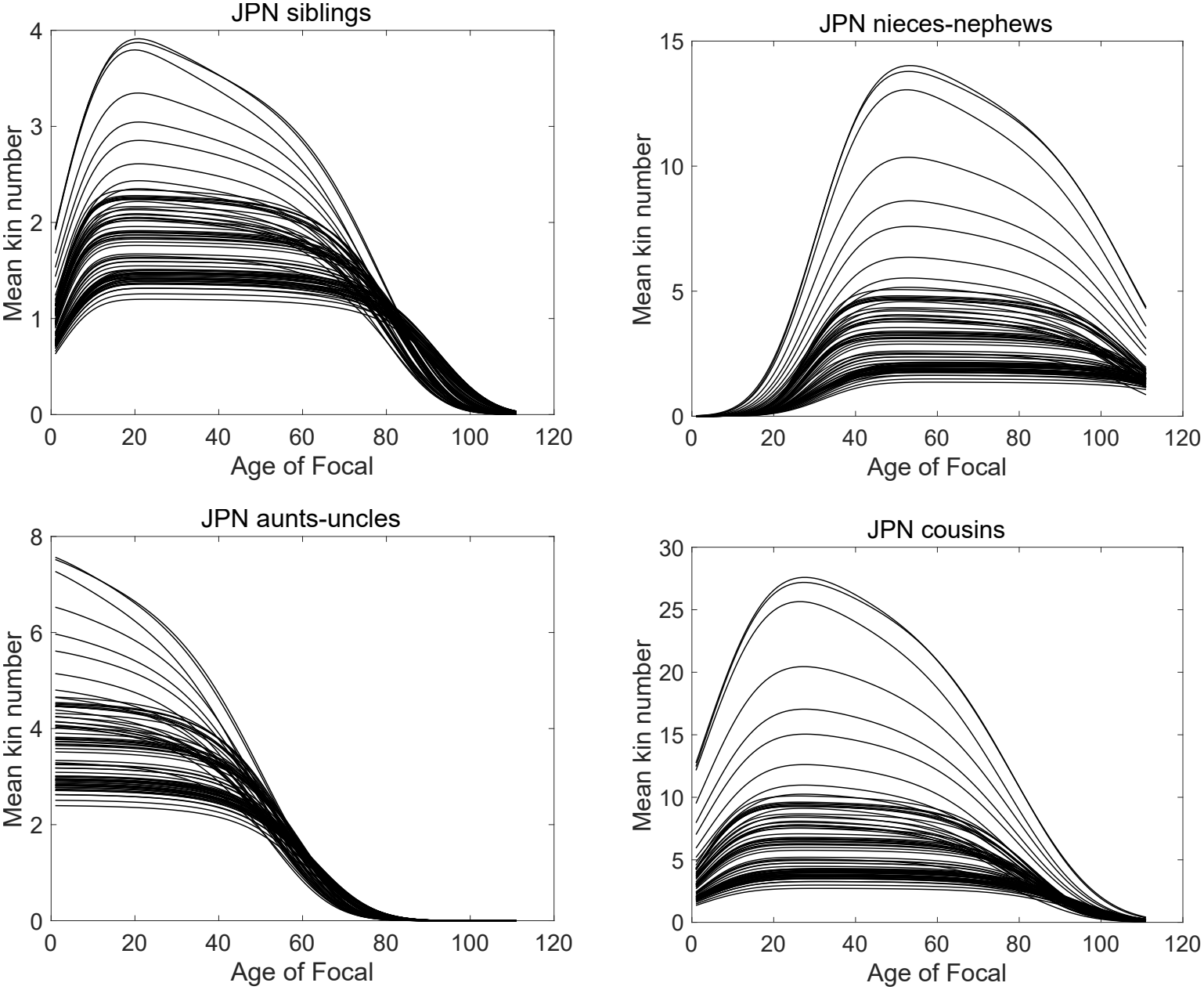
**Part 2**. Mean kin numbers for Japan over the demographic transition: siblings, nieces-nephews, aunts-uncles, cousins.

## Footnotes

1 For the curious, the corresponding graphs for all kin types are given in Appendix A

2 Ellis et al. (2024) used the concept, although not exactly these methods, to explore the evolution of menopause in toothed whales, in which overlap of post-reproductive females with kin provides an opportunity for the grandmother effect.

3 The “in this comparison” clause is important. Contributions to variance are always context-specific. See Lewontin (1974).

4 This problem arises in the economic context of treating income as a sum of components (e.g., earnings and investment income), just as nuclear kin are the sum of parents, sibs, and children (Shorrocks, 1982). The solution to the problem involves the covariance of each single component (e.g., children) with the aggregated sum (children plus parents plus siblings). I do not know how to derive that covariance for the kinship model; it is an interesting open research question.

5 As I write this, the American comedy show Saturday Night Live has just aired a skit that highlights, humorously but more pointedly than academic prose would do, this sort of unequal family care burden. See the video at https://youtu.be/-X9dxL17t1k?si=G8XMqlWOsPCEtP7U.

